# HybriTE: Unifying RNA Secondary Structure and Biochemical Priors for Translation Efficiency Prediction via Graph Neural Networks

**DOI:** 10.64898/2026.11.30.770136

**Authors:** Turgay Bulut, İlknur Karadeniz, Emre Sefer

## Abstract

Accurate prediction of mRNA translation efficiency (TE) remains challenging because regulatory information is distributed across transcript regions and depends on both sequence context and transcript-associated biochemical features. We introduce HybriTE (Hybrid Translation Efficiency), a structure-informed multimodal graph model that represents each transcript with region-aware bins connected by sequential and RNAplfold-derived edges and combines graph embeddings with biochemical annotations. On the primary human benchmark, HybriTE achieved an average Pearson correlation for transcript-level mean TE of 0.852, compared with 0.832 for a multimodal non-graph multilayer perceptron and 0.782 for biochemical-only LightGBM. In a secondary orthology-assisted mouse extension with transferred human biochemical annotations, HybriTE reached 0.800, compared with 0.770 for the multimodal perceptron and 0.732 for LightGBM. Ablation analyses indicate that the gain is multimodal: biochemical annotations provide the larger increment, while RNAplfold-derived structure information adds a smaller measurable improvement within the full predictor. Human perturbation analyses further characterize model reliance under controlled input neutralization. These results support structure-informed multimodal integration for TE prediction in annotation-rich endogenous transcriptomes. Our code and datasets are available at https://github.com/turgaybulut/HybriTE.

## I. Introduction

The regulation of protein synthesis is a central determinant of cellular state and response, linking transcript sequence and context to functional output across development, stress adaptation, and disease [1]–[4]. Translation efficiency (TE), commonly defined as the relationship between ribosome occupancy and transcript abundance, is therefore an important target for computational modeling. Interest in TE prediction has also grown in parallel with mRNA-based therapeutic platforms [5], although optimization in synthetic and therapeutic settings entails design constraints that differ from the endogenous transcript context studied here [6].

The determinants of TE are distributed across the transcript. Initiation-proximal features in the 5’ untranslated region (5’UTR), including local sequence context, upstream open reading frames (uORFs), and RNA structure, can influence ribosome recruitment and scanning [7], [8]. The coding sequence (CDS) contributes additional information through codon usage, elongation-associated effects, and related compositional signals [9]. Regulatory information is also present in the 3’ untranslated region (3’UTR) through features associated with RNA-binding proteins (RBPs) and microRNAs (miRNAs), together with broader 3’ end processing programs such as alternative polyadenylation [10]–[13]. Together, these signals suggest that TE is governed by a distributed transcript-level representation rather than by a single localized determinant.

Recent sequence-based predictors have shown that substantial TE-related signal can be learned directly from sequence. RiboNN was introduced for TE prediction, while Saluki is a related sequence-model architecture originally developed for mRNA half-life prediction and trained de novo on TE labels as a reference [14], [15]. The focus of this study is an annotation-rich endogenous setting in which biochemical annotations are available alongside the sequence. In this setting, we ask whether a structure-aware multimodal graph representation improves on non-graph controls with biochemical-only or comparable multimodal inputs, while using strong sequence-only models as contextual references. This comparison matters because sequence-only baselines alone do not isolate the contribution of multimodal integration, and TE predictors can be sensitive to changes in assay regime and sequence distribution [16].

To study this setting, we introduce HybriTE (Hybrid Translation Efficiency), a multimodal graph framework that represents each transcript using region-aware bins across the 5’UTR, CDS, and 3’UTR. These bins are connected by sequential backbone edges, RNAplfold-derived structure-informed edges [17], and a small set of heuristic long-range links inspired by 5’-3’ communication models [18]. The graph representation is modeled using graph neural networks (GNNs), which have been shown to be effective for distinct bioinformatics problems [19], [20]. This graph representation is paired with biochemical annotations derived from processed human RBP-binding and RNA-annotation resources [21], [22]. This formulation provides a structured inductive bias for integrating local composition, nonlocal structural priors, and annotation-rich transcript context.

Humans serve as the primary benchmark, and mice are included as a secondary orthology-assisted extension with transferred human biochemical annotations. We compare the full model with LightGBM as a biochemical-only non-graph control and a multilayer perceptron (MLP) receiving the same node features, structural-pair weights, and selected biochemical panel. RiboNN and Saluki serve as sequence-only references. We also evaluate a *-Bio* variant to quantify the contribution of multimodal integration and use human predictive-sensitivity analyses to characterize model reliance under controlled perturbation. Within this scope, we investigate whether the current structure-informed multimodal graph formulation provides a measurable advantage in endogenous TE prediction.

## II. Methods

### A. Data Collection and Preprocessing

We utilized the processed ribosome profiling and RNA-sequencing datasets compiled in [14], comprising matched transcriptomes and translatomes across 78 sources in the human compendium and 68 sources in the mouse compendium (cell lines and tissues). Transcripts were strictly filtered to retain sequences less than 12,288 nucleotides, resulting in a final dataset of 9,958 human and 8,770 mouse transcript records, with exactly one record per unique Ensembl gene ID in each species. TE labels were used as continuous regression targets on the processed compendium scale supplied by the RiboNN resource, and transcripts with missing TE in all biological sources were excluded. Missing TE targets were masked out when computing the regression loss, relying exclusively on the upstream compendium’s preprocessing and without additional outlier handling. For model development and evaluation, we used a random 10-fold outer cross-validation over the filtered transcript records. In each outer fold, one fold was held out as the final test set, and an inner validation split comprising 15% of the remaining training pool was drawn for early stopping and checkpoint selection, ensuring that each gene appeared in exactly one outer test fold. An audit confirmed zero overlap of gene IDs among the training, validation, and test partitions in all ten folds of each species. Because each gene contributes one transcript record, these random splits are also gene-disjoint and evaluate generalization to held-out genes within the sampled transcriptomes.

Biochemical features for the human dataset were obtained from the processed biochemical annotation resources accompanying the Saluki study [15]. The initial feature set drew on RNA-protein interaction and RNA annotation resources, including binding peaks for RBPs from the ENCORI [21] and ENCODE eCLIP databases [22] (with cell-line specific contexts preserved, e.g., [HepG2] or [K562]), as well as m6A-related proxy annotations [23], [24]. We retained the supplied log_10_(1 + count) values. The source resource assigns zero to genes without an annotated CLIP peak [15]; thus, zero denotes no recorded peak under the source assay coverage, not confirmed biological absence. An audit of all 371 biochemical columns in the human and orthology-transferred mouse input tables found no remaining missing numerical entries before HybriTE preprocessing. Consequently, the numerical zero-fill safeguard changed no entries, and training-fold mean or median imputation produced identical inputs in all ten folds of each species. To control dimensionality, we performed univariate feature selection separately within each human training fold and retained the top 100 biochemical features ranked by F-statistics aggregated across observed TE targets. The selected feature set from a given training fold was then reused for the corresponding validation and test partitions of that fold.

To enable the use of these features for mouse translation efficiency prediction, we designed an orthology-assisted cross-species feature transfer analysis to assess how the selected human biochemical feature space transfers to mouse under one-to-one orthology mapping. We identified human-mouse one-to-one orthologs via Ensembl BioMart [25] and mapped the fold-specific selected human biochemical feature vectors directly to their mouse counterparts without re-selection. Both input tables already contained one transcript record per gene, so transfer used Ensembl gene IDs without matching or averaging alternative transcript isoforms. Consequently, the mouse evaluation relies on this orthology-transferred feature space rather than native mouse biochemical assays and is restricted to genes with valid orthologs.

### B. Graph Construction and Feature Extraction

To capture structural and sequential dependencies in mRNA, we converted each transcript into a heterogeneous graph using a region-aware binning approach (Figure 1A). In the primary experiments, we used a fixed default discretization of 8 bins for the 5’UTR, 32 bins for the CDS, and 16 bins for the 3’UTR. The regional partition reflects distinct regulatory contexts: translational regulation by uORFs in the 5’UTR [26], codon-related signals along the CDS [27], and microRNA-associated regulation in the 3’UTR [28]. Fixing the regional bin counts ensures that each region has a consistent allocation and comparable relative positions across transcripts, while actual bin length remains encoded in the node features. The 56-node budget also bounds the size of the graph processed by the GNN, avoiding growth in node count with transcript length. The numerical allocation serves as a compact reference setting. This is a modeling choice for transcript-level prediction rather than a requirement of GNNs, which support variable-sized graphs. Nucleotide-level resolution therefore varies across transcripts, and structure-informed connectivity remains transcript-specific. We kept these settings fixed throughout the main benchmark and report local sensitivity analyses in the Results. Each node encodes nucleotide composition (A/U/G/C proportions), log-transformed bin length, relative position within its region, and the mean probability of being unpaired computed by RNAplfold [17] using a window size of 200 and a maximum span of 150.

**Fig 1.**
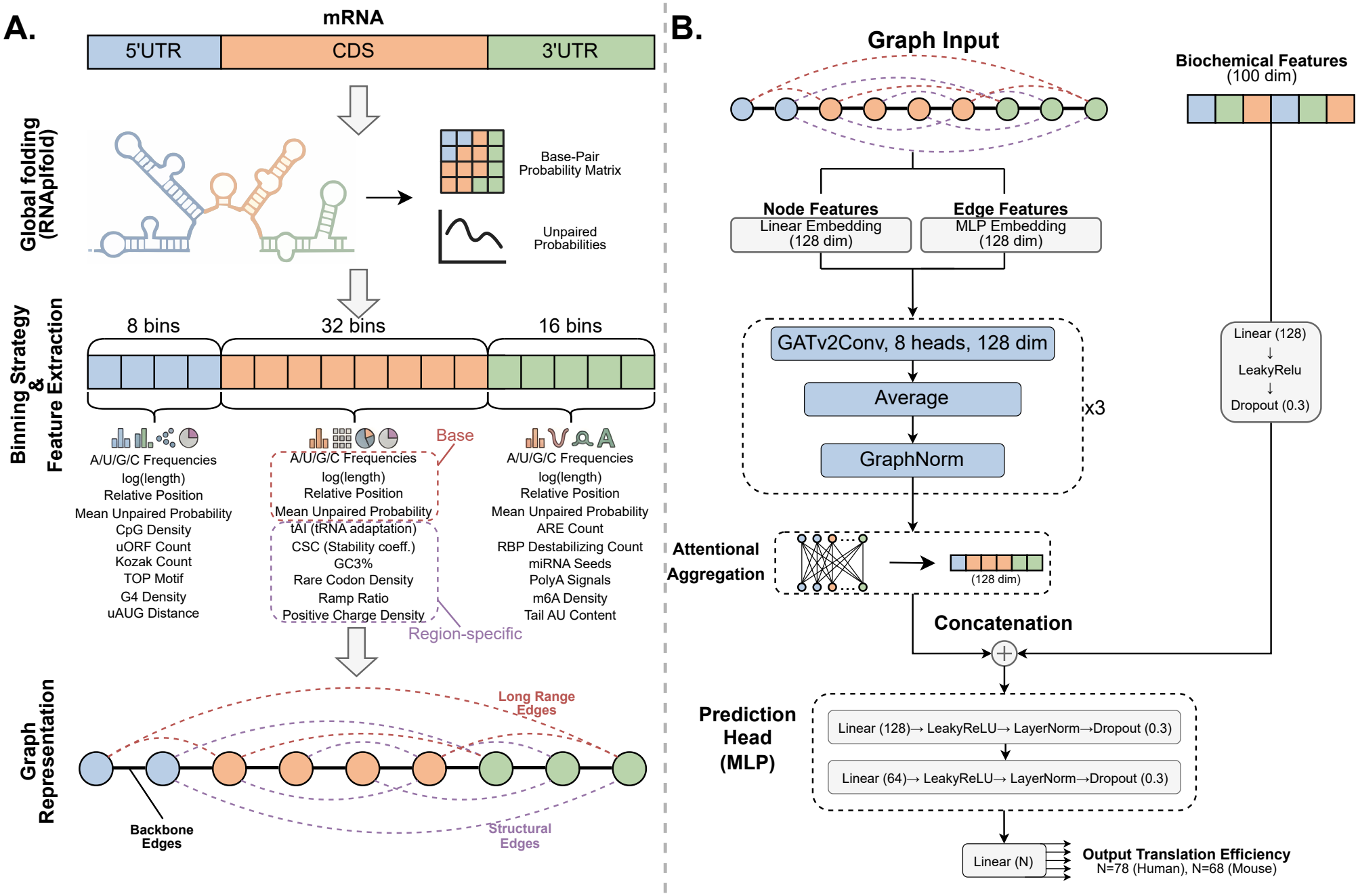
Graph construction and model architecture of HybriTE. **(A)** Each mRNA is segmented into 5’UTR, CDS, and 3’UTR, and, in the default graph construction used for the primary analyses, discretized into 8, 32, and 16 bins, respectively. RNAplfold provides base-pairing and unpaired-probability profiles that are aggregated per bin together with nucleotide composition, bin length, relative position, and region-specific regulatory priors (e.g., uORFs/Kozak/TOP and G-quadruplex features in 5’UTR; codon-usage and stability features in CDS; RBP/miRNA/ARE, poly(A) signals, m6A density, and terminal AU content in 3’UTR). Bins define graph nodes linked by backbone edges between adjacent bins, structure-informed edges induced by RNAplfold pairing probabilities, and long-range edges spanning region boundaries. **(B)** Node and edge features are embedded into a 128-dimensional latent space and processed by three stacked GATv2 layers (8 heads, 128 dim; head averaging), each followed by GraphNorm. Node states are pooled via attentional aggregation to yield a transcript embedding, which is concatenated with a 128-dimensional projection of 100 biochemical features and passed through a two-layer MLP to predict translation efficiency for all biological sources simultaneously (*N* = 78 for human, *N* = 68 for mouse).

**Fig 2.**
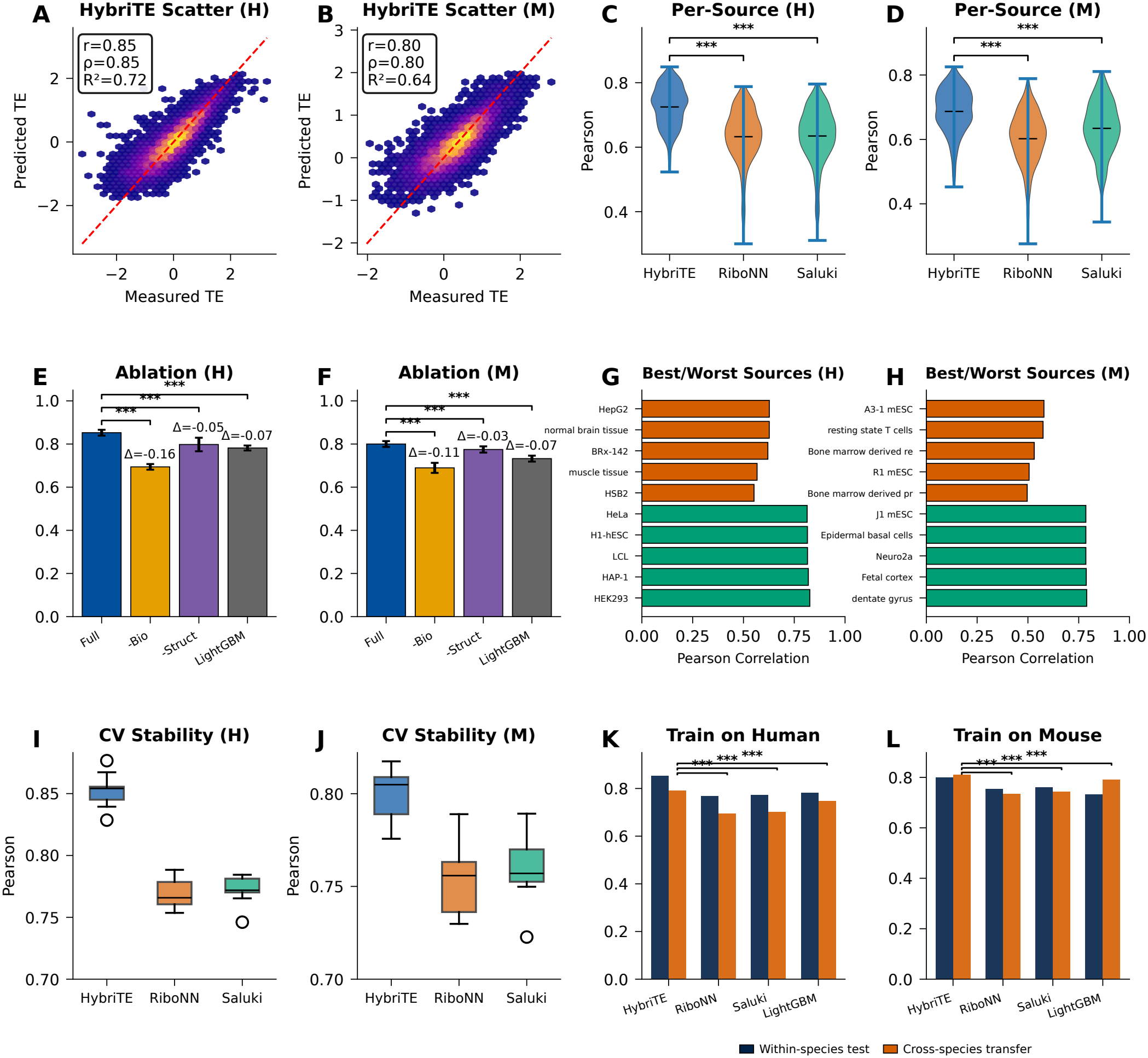
Benchmark, ablation, source-level, and transfer summaries for HybriTE. **(A, B)** Scatter plots of predicted versus measured transcript-level mean translation efficiency (mean TE) for human and mouse. **(C, D)** Distributions of per-source Pearson correlations across biological sources for HybriTE, RiboNN, and Saluki. **(E, F)** Comparisons of the full model with *-Bio, -Struct*, and the biochemical-only LightGBM control. **(G, H)** Best- and worst-performing biological sources ranked by HybriTE. **(I, J)** Fold-wise mean-TE Pearson across the 10 outer folds. **(K, L)** Within-species and orthology-assisted cross-species transfer summaries when training on human (K) or mouse (L). Asterisks denote exact two-sided paired Wilcoxon signed-rank tests across the 10 outer folds for the fold-wise comparisons shown in panels **(E, F, I–L)**. Panels **(C, D)** are descriptive and are not used for additional inferential claims.

**Fig 3.**
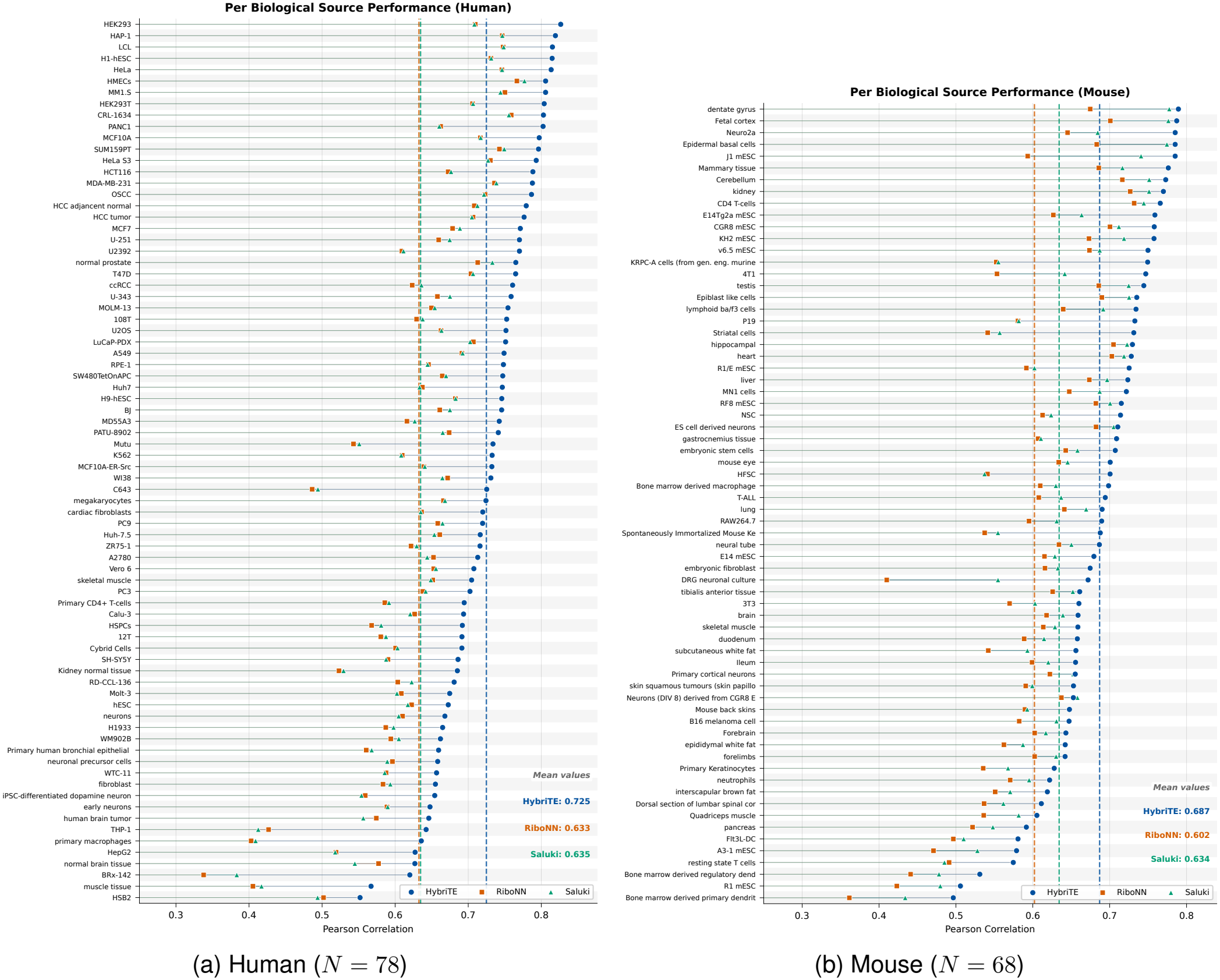
Per biological source performance across human and mouse. Pearson correlation between predicted and measured translation efficiency across transcripts is shown for each biological source, averaged across 10-fold cross-validation, comparing HybriTE, RiboNN, and Saluki. Sources are ordered by HybriTE performance; dashed vertical lines indicate model-wise means.

To assess variable-node representations, we additionally used 72-nt bins within each region in the human sensitivity analysis, retaining final partial bins and one placeholder node for an empty region. The width was fixed before predictive evaluation to approximate the default node budget on average while maintaining codon-aligned CDS bins. We reused the cached RNAplfold profiles, all ten split assignments, selected biochemical panels, model, and training settings.

Region-specific feature summaries were embedded directly into the node features. For 5’UTR bins, we included CpG density, log-counts of uORFs [26], Kozak [29], and terminal oligopyrimidine (TOP) motifs [30], G-quadruplex density [31], and the normalized distance to the nearest upstream AUG. For CDS bins, we included the mean tRNA adaptation index (tAI) [32], codon stability coefficients (CSC) [33], GC3 content, rare codon density, the ratio of ramp-to-body tAI [27], and the density of positively charged amino acid codons [34]. For 3’UTR bins, we encoded log-counts of AU-rich elements (AREs) [35], selected RBP motif features [21], [22], miRNA seed matches [28], and polyadenylation signals [36], together with m6A-related motif density as a proxy annotation [23], [24] and AU content in the terminal 50 nucleotides.

Edges were constructed to combine local adjacency with a structure-informed prior. First, bidirectional backbone edges connect adjacent bins within each region and across region junctions (5’UTR to CDS and CDS to 3’UTR), encoding a backbone indicator in the edge features. Second, structural edges connect distinct bins containing retained RNAplfold nucleotide pairs, including adjacent bins. In the default construction, nucleotide-pair probabilities below 0.001 are discarded, and retained probabilities are summed within each bin pair to obtain the structural edge weight. We treated this threshold as the default sparsity setting for the main model and assessed nearby thresholds in sensitivity analyses reported later in the Results. These weights summarize probabilistic folding support and are used here as a structure-informed prior, not as a literal description of a single folded state. Third, long-range edges consist of a small fixed set of heuristic bidirectional connections linking the 5’ and 3’ termini together with selected region boundaries when the relevant bins are present; these links are inspired by the 5’-3’ communication literature to serve as modeling priors for distal interactions [18]. This procedure yields one fixed graph summary per transcript and does not model condition-specific structural ensembles or translation-coupled remodeling. All edges are inserted in both directions to allow symmetric message passing and to preserve edge-type information using a 4-dimensional edge feature vector that encodes the edge type (backbone, structural, or long-range) via one-hot encoding and reserves the final dimension for the scalar structural weight.

### C. HybriTE Model Architecture

We used a graph attention network v2 (GATv2) [37] to encode each transcript graph (Figure 1B). The network accepts node features (*N ×* 13) and edge features (*M ×* 4) as input, projecting them into a 128-dimensional hidden space via linear embeddings. Edge processing applies two fixed transformations so that large raw structural weights do not dominate optimization. First, the raw weights *w* of structural edges from RNAplfold are transformed as log(1+*w · α*) with *α* = 1.5. Second, after an initial linear projection and refinement through an edge MLP (Linear with 128 units, GELU activation, and LayerNorm), the embeddings of structural edges are multiplied by a fixed message scaling factor (*β* = 1.5). These constants were chosen once during preliminary development on non-test data and then held fixed for all outer folds and both species; they were not re-tuned on any outer test fold. Together, these fixed settings keep structural-edge signals numerically comparable to backbone and long-range edges during attention computation.

The encoder is composed of three stacked GATv2 layers, each employing 8 parallel attention heads to capture complex dependencies between nucleotide bins. Unlike standard implementations that concatenate head outputs, we employ an averaging strategy to preserve the 128-dimensional latent space across layers while reducing variance. To improve generalization, we apply a stratified DropEdge regularization during training [38], randomly removing 10% of non-structural edges and 2% of structural edges. Each attention layer is followed by GraphNorm [39] to stabilize feature distributions and accelerate convergence.

Following graph encoding, node representations are aggregated into a transcript-level embedding using attentional pooling. This layer computes a scalar importance score for each node using a parameterized gating network (two-layer MLP: 128 *→* 64 *→* 1 with ReLU), allowing the model to place more weight on some transcript regions than others. This graph embedding is then concatenated with the biochemical features, which are projected into the same latent space by a separate MLP (128 hidden units, LeakyReLU, Dropout 0.3). The fused representation is finally fed into a regression head comprising two fully connected layers (128 and 64 units) with LeakyReLU activation, LayerNorm, and Dropout (0.3), predicting translation efficiency values for all biological sources simultaneously (*N* = 78 for human, *N* = 68 for mouse). During training, the loss is computed only on observed TE entries.

### D. Baseline Models

For comparative analysis, we evaluated our model against RiboNN, Saluki, LightGBM, and a multimodal MLP. RiboNN was implemented using its original architecture, a deep 10-layer one-dimensional convolutional neural network (CNN) with max pooling and LayerNorm, and received one-hot encoded sequences aligned at the start codon with an additional reading frame channel. Saluki, originally developed for mRNA half-life/stability prediction, was implemented with its original hybrid architecture, combining a 6-layer CNN encoder with a gated recurrent unit (GRU) to model sequential dependencies, and was retrained from scratch on TE labels using the same fold assignments as the other models. We additionally included LightGBM [40] as the main biochemical-only non-graph control: a fold-matched reimplementation of the classical biochemical-feature comparator highlighted by the RiboNN study, using only the selected biochemical feature panel and no graph-derived features. A separate LightGBM regressor was fitted for each biological source on the selected biochemical feature panel using standard regressor settings, a fixed random seed, and gain-based feature importance for model inspection. The retrained *-Struct* ablation removes structural edges and the RNAplfold-derived unpaired-probability node feature, testing their combined contribution; backbone and long-range edge effects are reported later as fitted-model sensitivity summaries. Sequence baselines were trained with their published architectural settings under the same data splits used for HybriTE.

For both species, the non-graph MLP received the same 56 *×* 13 node features flattened in transcript order, 1,540 upper-triangular structural-pair weights (zero for absent edges), four structural summaries (edge count and weight sum, mean, and maximum), and the same 100 fold-specific biochemical features. The 2,272 sequence/structure features and biochemical features entered separate branches with hidden widths (512, 256) and (128), respectively, followed by a concatenated regression head with hidden widths (256, 128) and 78 human or 68 mouse outputs. Hidden layers used GELU, LayerNorm, and dropout 0.3. Inputs were standardized using training-partition statistics only. The MLP used the same training, validation, and test assignments, observed-target masked mean-squared-error loss, and AdamW settings as HybriTE, without graph message passing. Checkpoint selection used validation loss, with a 100-epoch limit and early-stopping patience of 10.

### E. Implementation Details

All computational experiments were conducted using the PyTorch [41] and PyTorch Geometric [42] frameworks, with training workflows orchestrated via PyTorch Lightning [43] to improve reproducibility. All model training was performed on an NVIDIA T4 GPU. We used a fixed random seed (654) for stochastic operations, including dataset splitting, model initialization, and batch generation.

The HybriTE model was optimized using AdamW [44] with a learning rate of 1 *×* 10^*−*3^, weight decay of 1 *×* 10^*−*3^, and coefficients *β*_1_ = 0.9, *β*_2_ = 0.998. We used a batch size of 64 and gradient clipping with a maximum norm of 0.5. The learning rate was reduced by a factor of 0.5 after 8 validation epochs without improvement, down to a minimum of 1 *×* 10^*−*9^. These optimizer and regularization settings were fixed for the main package and were not re-tuned per fold.

We also performed a human-only architecture sensitivity analysis over GATv2 encoders with 2 or 3 layers and hidden dimensions of 64, 128, and 256, while keeping the split protocol and graph-construction procedure fixed. Performance varied only modestly across this local range, so we retained the default 3-layer, 128-hidden configuration for the main benchmark and report the sweep for robustness transparency. Training was executed for a maximum of 200 epochs, incorporating an early stopping mechanism that terminated training if validation loss failed to improve for 20 consecutive epochs. For HybriTE, model selection was based on validation loss within each outer fold; the held-out test fold was used only for final evaluation. Missing TE targets did not contribute to optimization or per-target metric calculation, and transcript-level mean TE was computed by averaging predictions and observations across the biological sources with available target values for that transcript. Following the evaluation protocol of RiboNN, our primary summary metric is Pearson correlation on transcript-level mean TE, with macro-averaged per-target metrics reported as a secondary summary. In cross-species transfer experiments, when the two species had different numbers of measured biological sources, transfer performance was summarized at the transcript level by averaging model outputs across the source-species targets and comparing them with the mean TE across the observed target-species sources. Unless otherwise noted, the emphasized fold-wise comparisons in the text and Table I were evaluated using exact two-sided paired Wilcoxon signed-rank tests across the 10 outer folds. Where figure-level markers are shown, they serve as compact visual annotations of the displayed comparisons.

For the human-only predictive sensitivity analysis used in Figure 5, we applied deterministic perturbation tests to the held-out predictions from each outer fold. Biochemical features were neutralized to fold-specific reference values, while node-level, region-level, and edge-type perturbations were evaluated in turn by neutralizing the corresponding inputs or removing the corresponding edge class. Sensitivity was scored as the drop in held-out transcript-level mean-TE Pearson relative to the unperturbed model, then aggregated across folds as a mean with 95% confidence intervals. Because deterministic neutralization can move inputs off-manifold and correlated features can share signal, these scores are interpreted as model reliance under the fitted predictor, not as causal or mechanistic importance.

**TABLE 1.** Mean ± standard deviation of transcript-level mean-TE Pearson across 10-fold cross-validation. Human is the primary benchmark; mouse uses transferred human biochemical annotations. Human fold-wise comparisons favored the full model over the multimodal MLP, biochemical-only LightGBM, *-Bio*, and *-Struct* (exact two-sided paired Wilcoxon tests, all *p <* 0.01). RiboNN and Saluki are sequence-only references; Saluki was retrained on TE labels. Best values are bold.

| **Model** | **Human** | **Mouse (orthology-assisted)** |
|---|---|---|
| **HybriTE** | **0.852 ± 0.014** | **0.800 ± 0.014** |
| HybriTE *-Struct* | 0.798 ± 0.031 | 0.775 ± 0.014 |
| HybriTE *-Bio* | 0.694 ± 0.013 | 0.689 ± 0.023 |
| Multimodal MLP | 0.832 ± 0.013 | 0.770 ± 0.011 |
| LightGBM | 0.782 ± 0.012 | 0.732 ± 0.014 |
| RiboNN | 0.769 ± 0.012 | 0.753 ± 0.019 |
| Saluki | 0.772 ± 0.011 | 0.761 ± 0.019 |

**TABLE 2.**
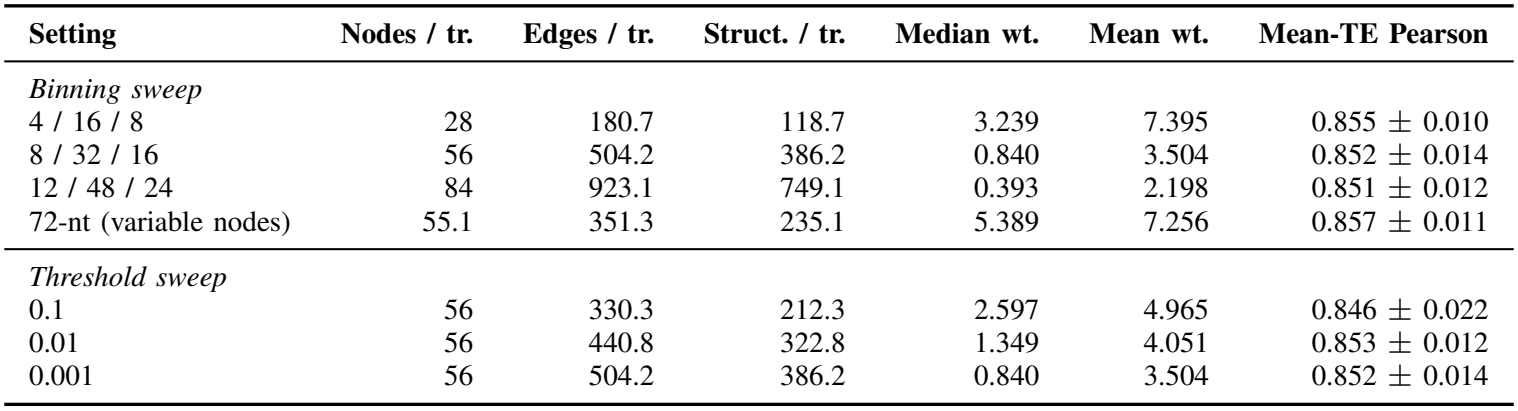
Human-only graph-construction sensitivity. The split protocol and training procedure were held fixed. Graph statistics describe the model-input graph across 9,958 human transcripts. For the 72-nt representation, the node count is the mean (range: 6–172); other node counts are fixed. Pearson values are mean ± sample standard deviation across ten folds.

**TABLE 3.** Human-only architecture sensitivity. The default 3-layer, 128-hidden configuration was used for the main benchmark, and nearby settings are reported for transparency.

| **Layers** | **Hidden dim** | **Mean-TE Pearson** | **Macro-target Pearson** |
|---|---|---|---|
| 2 | 64 | 0.857 ± 0.010 | 0.732 ± 0.009 |
| 2 | 128 | 0.856 ± 0.011 | 0.733 ± 0.009 |
| 2 | 256 | 0.859 ± 0.010 | 0.735 ± 0.010 |
| 3 | 64 | 0.849 ± 0.011 | 0.720 ± 0.012 |
| 3 | 128 | 0.852 ± 0.014 | 0.725 ± 0.014 |
| 3 | 256 | 0.857 ± 0.011 | 0.730 ± 0.010 |

**Fig 4.**
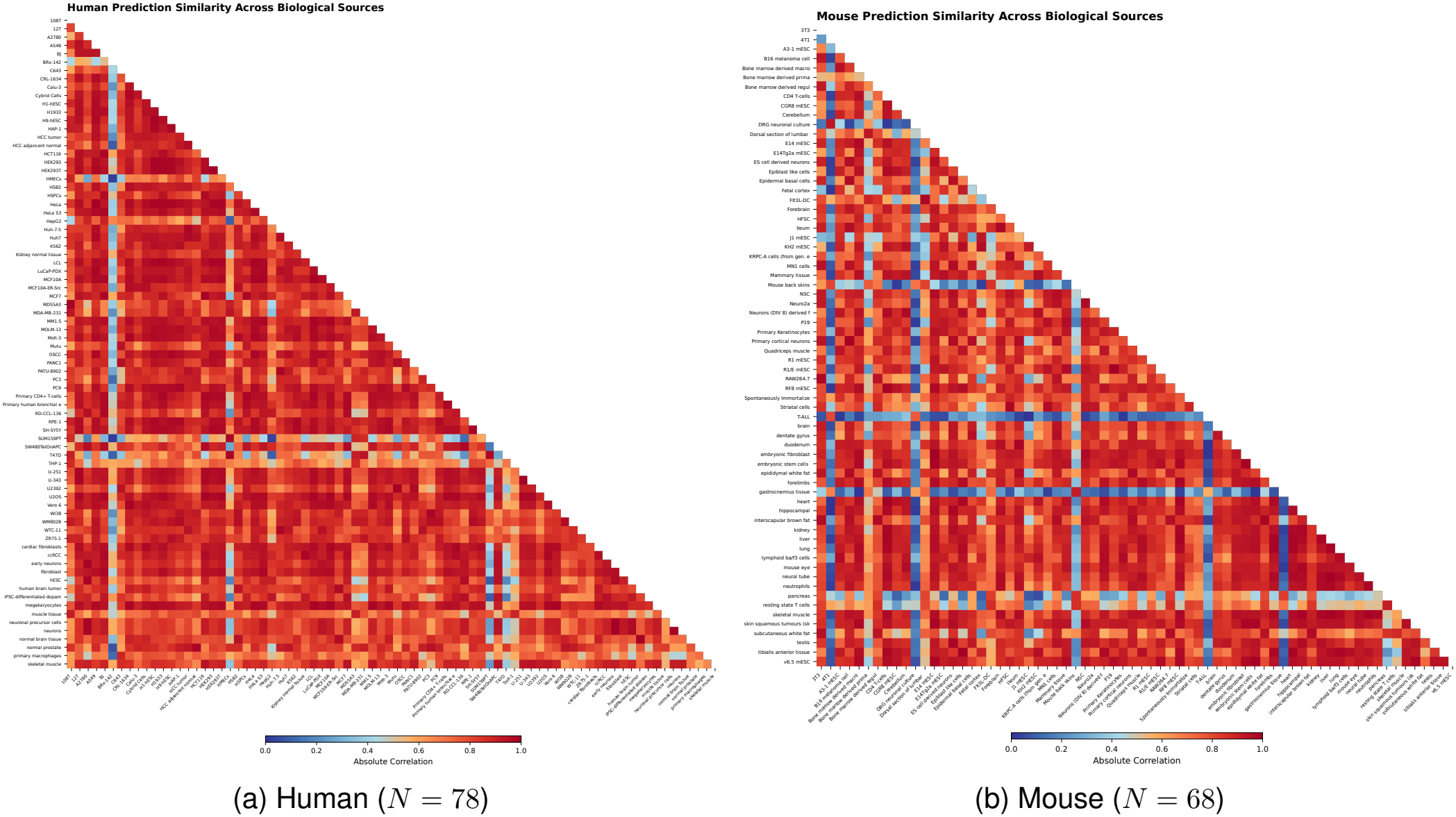
Prediction-similarity diagnostic across biological sources. Pairwise absolute Pearson correlation of predicted transcript-level translation-efficiency profiles is shown across biological sources for human and mouse. These matrices summarize similarity in model outputs and are intended as a diagnostic of prediction organization, not as evidence of biological similarity between sources.

**Fig 5.**
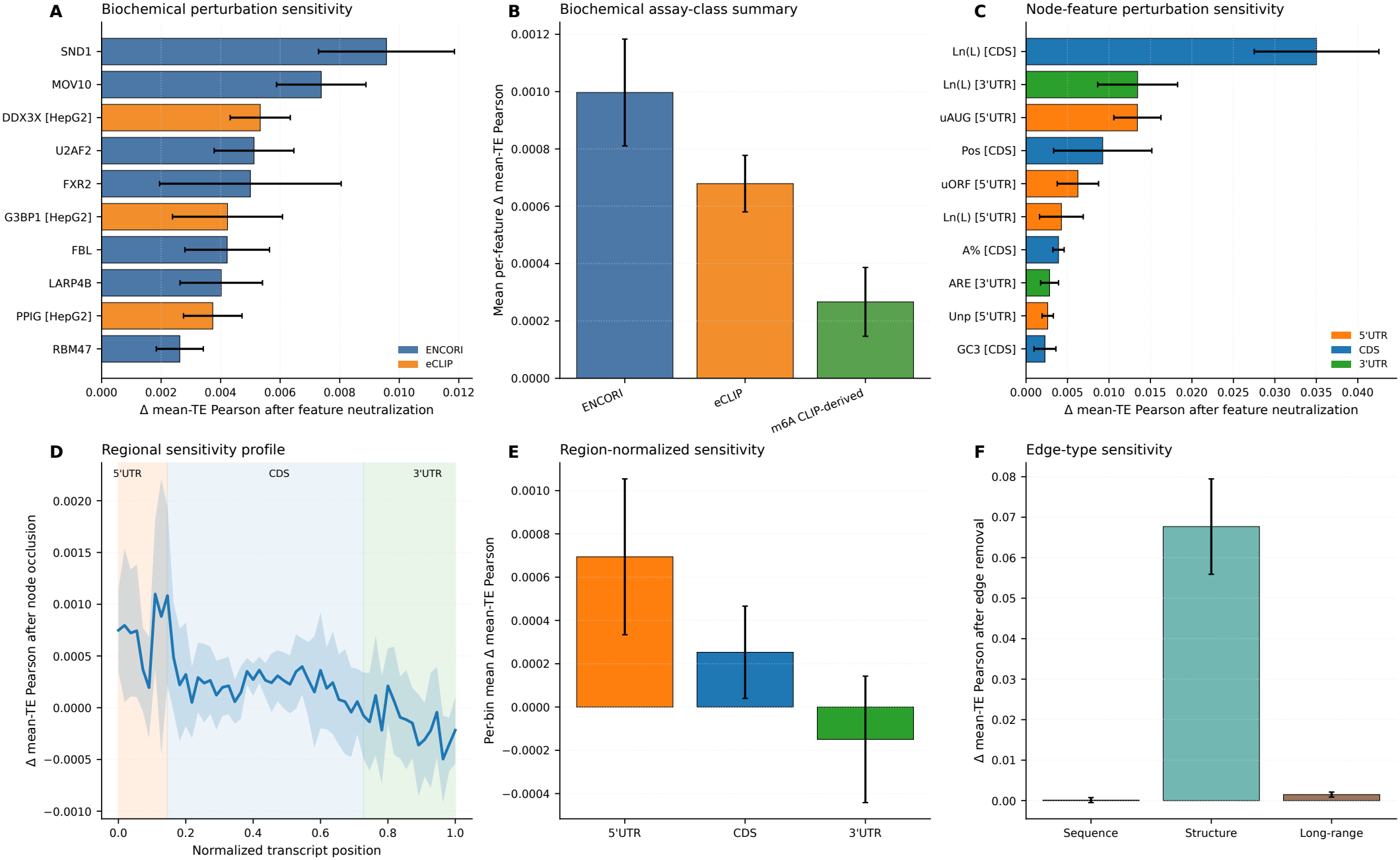
Human predictive sensitivity analysis of HybriTE. **(A)** Top biochemical features ranked by the drop in transcript-level mean-TE Pearson after feature neutralization. **(B)** Mean per-feature assay-class effects, grouped by annotation assay/database class. **(C)** Top node features ranked by perturbation sensitivity. **(D)** Regional sensitivity profile across normalized transcript position. **(E)** Mean per-bin region-normalized effects for the 5’UTR, CDS, and 3’UTR. **(F)** Edge-type sensitivity for backbone (sequence-adjacent), structure, and long-range edges. Panel F shows post hoc edge-type perturbations of the fitted model; the separately retrained *-Struct* ablation also removes the unpaired-probability node feature. All panels are human-only and quantify predictive sensitivity under perturbation.

All source code, trained model weights, and data generation scripts are available at https://github.com/turgaybulut/HybriTE.

## III. Results

### A. Human Benchmark and Direct Comparisons

We first evaluated HybriTE on the primary human benchmark dataset, comparing it with the biochemical-only LightGBM baseline and the multimodal MLP. Across the 10 outer folds, HybriTE reached an average Pearson correlation for transcript-level mean TE of 0.852 ± 0.014, compared with 0.782 ± 0.012 for LightGBM (Table I; Figure 2A, E); the full model outperformed the baseline in all 10 folds (exact two-sided paired Wilcoxon signed-rank test, *p* = 0.00195). The multimodal MLP reached 0.832 ± 0.013, giving a mean paired improvement of 0.020 for HybriTE, which was higher in all 10 folds (*p* = 0.00195; Table I). As secondary sequence-only references, RiboNN reached 0.769 ± 0.012, and Saluki, originally developed for mRNA half-life/stability prediction and retrained here from scratch on TE labels, reached 0.772 ± 0.011. These sequence baselines provide contextual reference points alongside the multimodal MLP and biochemical-only LightGBM comparisons. Fold-wise benchmark stability for HybriTE, RiboNN, and Saluki is summarized in the human stability panel (Figure 2I). As a secondary summary beyond transcript-level mean TE, HybriTE reached a macro-target Pearson correlation of 0.725±0.014 on the human benchmark.

### B. Component Contributions and Fold Stability

We next quantified the contributions of biochemical annotations and RNAplfold-derived structure information (Figure 2E). On the human benchmark, removing biochemical features reduced mean-TE Pearson to 0.694 ± 0.013, and the full model was higher in all 10 folds, indicating that most of the performance gain arises from multimodal integration with biochemical annotations. The *-Bio* variant remained below both RiboNN and Saluki in all 10 folds. Jointly removing structural edges and the unpaired-probability node feature produced a smaller decrease, to 0.798 ± 0.031; the full model was higher in 9 of 10 folds, with the fold-wise Wilcoxon comparison again favoring the full model (Table I). Notably, the *-Struct* variant still outperforms the biochemical-only LightGBM (0.782 ± 0.012), as it benefits from localized sequence-based node features (e.g., tAI, uORFs, Kozak motifs) that are absent in the baseline. Within the current predictor, this comparison indicates that RNAplfold-derived structure information adds a smaller but measurable increment on top of the localized sequence and biochemical signals. Taken together, the ablations support a multimodal gain in which biochemical annotations provide the larger contribution and RNAplfold-derived structure information provides the smaller increment.

Human-only robustness checks are summarized in Tables II and III. The coarse, default, and fine discretizations used 28, 56, and 84 nodes and achieved mean-TE Pearson correlations of 0.855 ± 0.010, 0.852 ± 0.014, and 0.851 ± 0.012, respectively, supporting stable predictive performance across the tested fixed resolutions. The default uses fewer nodes and edges than the fine representation (56 versus 84 nodes; 504 versus 923 mean edges per transcript), without lower mean predictive performance in this comparison. With 72-nt bins and transcript-dependent node counts, HybriTE achieved 0.857 ± 0.011. The mean paired increase over the default was 0.0042 (descriptive two-sided paired Wilcoxon signed-rank test, *p* = 0.160). Predictive performance thus remained strong under both fixed and variable-node representations.

Increasing the structure threshold from 10^*−*3^ to 10^*−*2^ and 10^*−*1^ reduced the mean structural edges per transcript from 386 to 323 and 212, while increasing the mean/median structural edge weight from 3.50/0.84 to 4.05/1.35 and 4.96/2.60, respectively. Thus, the 10^*−*2^ threshold stayed close to the default, whereas 10^*−*1^ reduced graph density and produced a modest performance drop with higher variability. The architecture sweep also remained within a narrow range. Some nearby settings were numerically similar to or slightly above the default, including the 2-layer/256-hidden variant, but the spread was small and these human-only sweeps are reported only as local robustness checks rather than as post hoc model selection. We therefore retained the default 3-layer, 128-hidden model as the fixed reference setting for the benchmark, ablation, and transfer experiments.

### C. Orthology-Assisted Cross-Species Feature Transfer Analysis

The mouse was analyzed as a secondary orthology-assisted transfer extension with transferred human biochemical annotations. Within this setting, HybriTE reached a mean-TE Pearson correlation of 0.800 ± 0.014, compared with 0.732 ± 0.014 for the biochemical-only LightGBM baseline, 0.753 ± 0.019 for RiboNN, and 0.761 ± 0.019 for Saluki retrained on TE labels (Table I; Figure 2B, F). The multimodal MLP reached 0.770 ± 0.011; HybriTE was higher in all 10 folds, with a mean paired difference of 0.030 (exact two-sided paired Wilcoxon signed-rank test, *p* = 0.00195). The MLP provides the comparable-input non-graph comparison, LightGBM is biochemical-only, and RiboNN and Saluki serve as contextual sequence-only references. The macro-target Pearson correlation for HybriTE was 0.687 ± 0.010. The full model was higher than LightGBM, *-Bio*, and *-Struct* in all 10 folds. As in humans, the *-Bio* variant was below both RiboNN and Saluki in all 10 folds, whereas the *-Struct* ablation produced a smaller decrease to 0.775 ± 0.014. Fold-wise benchmark stability for HybriTE, RiboNN, and Saluki is summarized in the mouse stability panel (Figure 2J).

We also evaluated cross-species transfer without species-specific retraining as a secondary robustness analysis using the transfer panels (Figure 2K, L). When trained on human and evaluated on mouse, HybriTE reached 0.790, compared with 0.747 for LightGBM, 0.694 for RiboNN, and 0.700 for Saluki. When trained on mouse and evaluated on human, HybriTE reached 0.811, compared with 0.792 for LightGBM, 0.735 for RiboNN, and 0.743 for Saluki. In both transfer directions, the HybriTE transfer score exceeded LightGBM, RiboNN, and Saluki in all 10 folds. Because this analysis relies on orthology-transferred features and reduces outputs to transcript-level mean TE when source and target spaces differ, we interpret it descriptively as supportive robustness evidence within the transferred-feature setting. The HybriTE-versus-LightGBM comparison remains the fairest biochemical-only transfer readout, whereas the sequence-baseline transfer numbers remain secondary.

### D. Source-Resolved and Cross-Source Diagnostics

Source-resolved summaries against the plotted sequence baselines were broadly consistent with the pooled metrics (Figure 2C, D, G, H; Figure 3a and 3b). These source-level comparisons are descriptive and should be read alongside the multimodal MLP, biochemical-only LightGBM, and *-Bio* comparisons above; as in Figure 2, the plotted overview emphasizes the sequence-only references for readability while the non-graph comparisons are summarized in Table I. Table IV summarizes how often HybriTE exceeded each listed comparator at the biological-source level. In humans, the highest source-level correlations were observed for HEK293 (0.827), HAP-1 (0.819), and LCL (0.815), whereas HSB2 (0.552), muscle tissue (0.567), and BRx-142 (0.620) were among the lowest. In mice, the highest source-level correlations were observed for dentate gyrus (0.789), fetal cortex (0.787), and Neuro2a (0.785), whereas bone marrow-derived primary dendritic cells (0.497), R1 mESC (0.506), and bone marrow-derived regulatory dendritic cells (0.531) were among the lowest.

**TABLE 4.** Biological sources where HybriTE exceeds each comparator. Counts are based on mean per-source Pearson correlation across folds.

| **Comparator** | **Human** | **Mouse** |
|---|---|---|
| LightGBM | 78/78 | 68/68 |
| RiboNN | 78/78 | 68/68 |
| Saluki | 78/78 | 67/68 |

### E. Cross-Source Similarity of Predicted Profiles

As a diagnostic of model behavior, we examined pairwise absolute Pearson correlations among predicted source profiles for human and mouse (Figure 4a and 4b). These matrices summarize how similarly the fitted model organizes transcript-level predictions across biological sources and can help identify shared versus source-specific prediction patterns. Because they are computed from predictions rather than measurements, they should not be interpreted as biological similarity among the measured sources.

### F. Human Predictive Sensitivity Analysis

Finally, we examined predictive sensitivity in the human model by perturbing biochemical features, node features, transcript regions, and edge types (Figure 5). At the biochemical assay-class level (Figure 5B), the mean per-feature perturbation effect was largest for ENCORI annotations (0.000997), followed by eCLIP (0.000679) and m6A CLIP-derived annotations (0.000266). The highest-scoring individual biochemical features in this analysis (Figure 5A) were SND1 (0.00957), MOV10 (0.00738), DDX3X [HepG2] (0.00533), U2AF2 (0.00512), and FXR2 (0.00500). Among node features (Figure 5C), the largest perturbation effects were observed for CDS length (0.0350), 3’UTR length (0.0135), 5’UTR uAUG (0.0134), CDS positively charged codon density (0.00925), and 5’UTR uORF (0.00625).

Although several of the strongest individual node features arose in CDS bins, region-normalized sensitivity across the transcript (Figure 5D), summarized as a mean per-bin effect (Figure 5E), was highest in the 5’UTR (0.000694 [0.000334, 0.001054]), followed by the CDS (0.000253 [0.000040, 0.000466]), while the 3’UTR summary was near zero (*−* 0.000149 [*−* 0.000442, 0.000143]). Edge perturbations (Figure 5F) were dominated by structure edges (0.067684 [0.055902, 0.079466]), with substantially smaller effects for long-range edges (0.001495 [0.000878, 0.002111]) and backbone (sequence-adjacent) edges (0.000131 [*−* 0.000489, 0.000751]). These edge-type values represent post hoc marginal perturbation effects on the fitted model rather than retrained benchmark ablations. The small marginal effect of backbone edge removal suggests that sequential information is robustly and redundantly encoded within the model via the ordered binning scheme, relative positional node features, and the denser structure-informed edge set.

## IV. Discussion

In the present annotation-rich endogenous setting, our results demonstrate that HybriTE improves transcript-level TE prediction within the gene-disjoint random benchmark through multimodal integration of biochemical annotations and structure-aware graph connectivity. The MLP comparisons in both species support the benefit of HybriTE’s graph-based formulation when comparable sequence, structural, and biochemical information is available. These comparisons evaluate the complete model architectures under the reported training settings. LightGBM provides a biochemical-only control, while RiboNN and Saluki [14], [15] remain sequence-only references. The similar performance obtained under nearby graph settings and architecture variants further suggests that the reported behavior is locally robust and not tied to a single fragile configuration.

The ablation pattern indicates that biochemical annotations supply the larger increment, whereas RNAplfold-derived structure information contributes a smaller incremental gain. Notably, the *-Bio* variant underperformed the sequence-only baseline architectures (CNN and CNN+GRU). The fixed 56-bin representation provides compact summaries of regional sequence and structural signals for integration with biochemical annotations. These summaries encode motif-related features and pairing support, although exact motif positions and within-bin pairing details are not retained. The fixed-resolution and variable-node analyses support strong transcript-level prediction across the tested representations. We retain the fixed default for consistent regional allocation and a bounded per-transcript node budget. In this formulation, RNAplfold-derived edges serve as a probabilistic structural prior derived from pairing propensities [17]. This probabilistic approach is advantageous because cellular RNAs sample dynamic structural ensembles and can be remodeled during translation [45]. The resulting interpretation is therefore moderate: in endogenous transcripts with matched annotations, RNA structure information can improve the full multimodal model.

The predictive-sensitivity analyses provide a more nuanced view of what the fitted human model relies on. At the feature level, several of the strongest perturbation effects arose in CDS bins, including transcript length and codon-related quantities, which is consistent with a substantial literature linking coding-region composition, codon usage, and elongation-related regulation to translational output and downstream mRNA stability [9], [27], [46]–[48]. At the same time, when these effects were summarized at the region level, the 5’UTR showed the largest aggregate sensitivity, consistent with the central role of initiation-proximal sequence and structure in modulating ribosome recruitment and scanning [7], [8]. Edge perturbations were dominated by structure edges. The near-zero marginal effect of backbone edge perturbation does not imply sequence order is irrelevant; rather, because nodes encode relative positional features and sequential dependencies are partially redundantly encoded by the structure edges, the trained model can effectively compensate for masked backbone edges. The smaller long-range effect relative to structure edges fits a restrained interpretation in which the main graph contribution is local-to-mesoscale structural context rather than strong reliance on distal architectural links. The weak aggregate 3’UTR signal in this benchmark should not be taken to mean that 3’UTR regulation is unimportant in general, given the broad roles of microRNA-mediated control, RBP binding, and alternative polyadenylation in post-transcriptional regulation [11], [12]. Taken together, these observations support a mixed model of prediction in which initiation-proximal and coding-region determinants are both informative. They should not, however, be read causally: perturbation sensitivity quantifies model reliance under the fitted predictor and can be influenced by correlation structure among features, annotations, and transcript regions. This interpretation aligns with recent recommendations for interpretable machine learning in computational biology, emphasizing that explanation outputs are model-dependent and do not independently establish biological mechanisms [49]. Because HybriTE is trained jointly across multiple biological sources, the shared encoder may capture predictive regularities common across sources; however, the cross-source similarity diagnostics are included only to summarize model-output organization and not to establish a shared biological regulatory grammar.

The scope of the current evidence remains limited. Mouse experiments and transfer analyses provide supportive results under an orthology-assisted extension in which human biochemical annotations are propagated to mouse one-to-one orthologs, and cross-species evaluation is reduced to transcript-level mean TE when output spaces differ. Gene-level orthology does not establish conservation of isoform-specific UTRs or regulatory binding. The transferred annotations therefore serve as human-derived priors; evaluation using native mouse biochemical assays remains an important extension. The current splits separate gene identities but do not control sequence similarity between distinct genes, including paralogs; evaluation under explicit sequence-similarity control remains a useful extension. The study is also confined to endogenous, annotation-rich transcripts rather than synthetic therapeutic constructs, where the availability and interpretation of biochemical features may differ substantially. This distinction matters because synthetic design settings explicitly co-optimize structure, stability, and translation under constraints that differ from endogenous transcriptomes [6]. It is also important in light of recent analyses showing that translation predictors can degrade under distribution shift across assays, sequence contexts, and construct types [16]. Extending HybriTE beyond the present setting will therefore require evaluation regimes that are aligned with the intended deployment domain, including stricter split strategies and matched annotations for non-endogenous sequence spaces.

## V. Conclusion

In summary, within this annotation-rich endogenous benchmark, HybriTE improves transcript-level translation-efficiency prediction relative to biochemical-only LightGBM and a multimodal non-graph MLP by combining biochemical annotations with a structure-informed graph representation. The ablation pattern indicates a multimodal gain: biochemical features provide the larger contribution, while RNAplfold-derived structure information adds a smaller incremental benefit. The accompanying predictive-sensitivity analyses help identify which inputs the fitted human model relies on most strongly, indicating initiation-proximal and coding-region determinants are informative.

While the present study involves specific modeling choices, such as a fixed discretization that inherently differs from base-resolution sequence modeling and the application of human biochemical annotations to mouse orthologs, the current results support the conclusion that combining biochemical priors with a structure-informed graph representation can improve prediction within the present annotation-rich endogenous setting. Future extensions could incorporate richer experimentally measured structures [7], [45], while broader evaluation regimes can help assess performance under distribution shifts across assays and sequence contexts [16]. Ultimately, HybriTE offers a structure-aware multimodal framework for studying translation-efficiency prediction in endogenous transcriptomes.

## Acknowledgements

Acknowledgments

The authors thank the anonymous reviewers for their valuable suggestions. This research was funded by TUBITAK (Scientific and Technological Research Council of Turkey) 1001 Project with grant number 125E217.

**Turgay Bulut** is an M.S. student in the Department of Artificial Intelligence and Data Engineering at Ozyegin University, Turkey. He received his B.S. in Computer Science from Ozyegin University in 2025. His research focuses on deep learning methods for RNA biology and post-transcriptional gene regulation, including predictive modeling of RNA dynamics and regulatory mechanisms.

**İlknur Karadeniz** obtained her Ph.D. in Computer Science from Bogazici University in 2019. She conducted research as an associate researcher at the University of Cambridge between 2022 and 2023. She is currently an assistant professor in the Computer Engineering Department at Galatasaray University and an affiliated researcher at the University of Cambridge Language Technology Laboratory. Her research focuses on bioinformatics, natural language processing, and machine learning applications on biomedical text.

**Emre Sefer** obtained his Ph.D. in Computational Biology from Carnegie Mellon University in 2015. After completing his Ph.D., Dr. Sefer was a postdoc in the CMU Machine Learning Department with Ziv-Bar Joseph. He is currently an associate professor in the Department of Artificial Intelligence and Data Engineering at Ozyegin University. His research focuses on bioinformatics and machine learning applications on financial data.

